# DynaVista: stochastic modeling of discrete dynamical systems in Python

**DOI:** 10.64898/2026.12.16.774381

**Authors:** Daniel Plaugher

**Affiliations:** Division of Hematology and Cell Therapy, Department of Internal Medicine, University of Kentucky

**Keywords:** dynamical systems, stochastic modeling, regulatory networks

## Abstract

**Motivation:** Faithfully modeling cellular signaling pathways is a central challenge in systems biology. Real networks are inherently noisy, multiscale, and stochastic, which is where static and deterministic models fall short. The Stochastic Discrete Dynamical System (SDDS) framework provides an approach that allows gene regulatory network (GRN) dynamics to be studied under adjustable stochastic update schedules. SDDS has been applied to a range of published cancer and immune-signaling models, but to date has had limited availability (MATLAB/Octave). Further, its components were disconnected, limiting its accessibility to the largely Python-based systems biology community.

**Results:** DynaVista is a pure-Python implementation of SDDS, presented as a modular toolkit that can be readily extended. DynaVista builds SDDS models from networks written in several common discrete and polynomial formats, simulates stochastic dynamics, and screens the effects of node mutations and therapeutic controls. DynaVista also computes the propensity-weighted stationary distribution for small networks, with a sampled ranking estimate for larger ones. DynaVista was benchmarked against its MATLAB parent using five biological networks (6-69 nodes) and synthetic networks (5-2000 nodes) on equivalent hardware. Model construction was faster across all five networks (up to 44x faster) and runtime improvement scaled with network size (23x faster on largest network). Using a fixed model, throughput was approximately 2.3-fold higher across ensemble sizes. As implemented, it is the first open-source Python implementation of the SDDS framework, bringing the approach into an ecosystem widely used for systems biology modeling.

**Availability:** DynaVista (v0.7.0) requires Python ≥ 3.10 and is released under the MIT license.

- Source code: https://github.com/drplaugher/DynaVista
- Documentation: https://drplaugher.github.io/DynaVista (MkDocs)
- Package: pip install DynaVista
- DOI: 10.5281/zenodo.25204184

## 1 Introduction

Boolean networks (BNs) are a common framework for modeling gene regulation, signal transduction, and cellular decision-making. Discrete networks (e.g. BNs) focus on the mechanics and logic of the system to provide a coarse-grained description of signaling networks. These models have an effective track record for capturing complicated dynamics of biological systems and discovering potential targets through *phenotype control theory* [1, 2]. Within a BN there are three main components: structure (wiring diagram), functions (regulatory rules), and dynamics. Each gene, metabolite, or protein is represented by a binary node, with edges indicating regulatory interactions. Logical rules (AND, OR, and NOT) determine the next state of each node based on the current states of its incoming regulators at discrete time steps. Lastly, we broadly define an attractor as a minimal set of states from which there is no escape as the system evolves, and an attractor with a single state is called a fixed point. Under deterministic updates, the dynamics of a finite BN will eventually reach a fixed point or a cyclic attractor [2, 3]. These attractors can be associated with network phenotypes, where the states of a subset of variables are used as phenotypic readouts.

Synchronous updates produce deterministic dynamics, where all nodes are updated simultaneously (i.e. in sync). This gives a single trajectory from each initial state and does not explicitly account for the inherent noise and variability present in gene regulation. In contrast, random asynchronous updating can produce stochastic dynamics, where a randomly selected node is updated at each time step. The SDDS framework [1-3] takes a distinct approach: all nodes evaluate their rules using the current state of incoming signals, but each transitions to its next state according to its own activation or deactivation propensity. Thus, multiple nodes can change at a given time step, and Markov chain tools can be used to study long-term network dynamics.

Our simulator was originally created and used to derive aggressiveness scores and precision target options for pancreatic cancer models from simulated attractor probabilities and TCGA data [4-6]. It has also been implemented on several other models [7]; however, the SDDS toolkit has only been maintained in MATLAB. Since MATLAB is license-based, this creates the first practical barrier. Secondly, several mature Python and R tools already exist for BN analysis [8-14], with capabilities including deterministic dynamics, attractor computation, and control. Here, DynaVista is introduced to bring the SDDS workflow, including propensity-based simulations and Google-matrix stationary distribution analysis, into Python. DynaVista expands the functionality of our previous toolkit to build networks, simulate stochastic trajectories and ensembles, test mutational and control impact, and analyze the resulting trajectories; all within one environment and more efficiently. Further, it is readily expandable and is intended to complement existing dynamical network workflows DynaVista implements the SDDS activation/deactivation-propensity formalism in Python, adds a Google-matrix stationary analysis for small networks, and integrates with common Boolean formats.

## 2 Methods

Below is an overview of key discrete and Boolean model concepts. For more robust details and proofs, see the **Supplementary Materials**, Section 2 of [2], or [15, 16]. A code implementation and functionalities summary is also included below.

### 2.1 Stochastic discrete dynamical systems

In general, discrete models can be used with discrete time and either continuous or discrete functions. A fundamental concept for discrete-time models is the recurrence relation. A function *x* on the nonnegative integers is recursively defined if *x(n)* is a function of the values of *x* at some or all of numbers less than *n* so that

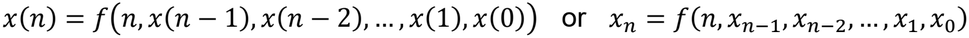

We also require initial conditions in order to begin the recursion relation. Within a BN, given *n* binary variables, we define a Boolean network as an *n*-tuple of coordinate functions

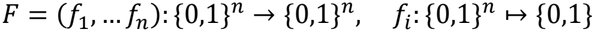

The wiring diagram of *F*, call it *W*, is then defined as a directed graph with *n* nodes {*x*_1_, *x*_2_, …, *x*_*n*_} such that there is an edge in *W* from *x*_*j*_ to *x*_*i*_ if *f*_*i*_ depends on *x*_*j*_. That is,

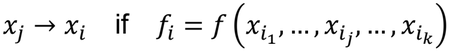

Within *W* we denote positive edges (activation) as *x*_*j*_ → *x*_*i*_ and negative (inhibition) edges as *x*_*j*_ ⊣ *x*_*i*_ (or sometimes *x*_*j*_ ⊸ *x*_*i*_). The dynamics of *F* can be described as: (1) trajectories for all 2^*n*^ possible initial conditions, or (2) a directed graph of the phase space (also called state space) of *F* with vertex set *S*^*n*^ and edge set {(*s, f*(*s*))|*s* ∈ *S*^*n*^}. Simply put, in a BN, *S* is the set of all possible states, and their respective transitions according to the model *F* form the state space.

An SDDS of the variables (x_1_, x_2_, …, x_n_) is a collection of *n* triples denoted,

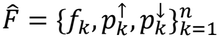

where

- *f*_*k*_: {0,1}^*n*^ → {0,1} - update function for *x*_*k*_
- 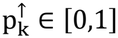 - activation propensity
- 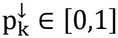 - deactivation propensity

for *k* = 1, …, *n*. If x = (x_1_, …, x_n_) ∈ S and y = (y_1_, …, y_n_) ∈ S, then the probability of transitioning from state *x* to state *y* is

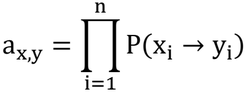

where

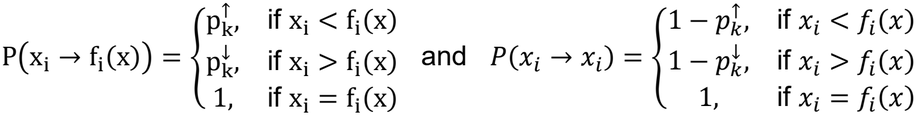

Then *P*(*x*_*i*_ → *y*_*i*_) = 0 for any *y*_*i*_ ∉ {*x*_*i*_, *f*_*i*_(*x*)}. When propensities are set to *p* = 1, we have a traditional BN [2, 4, 5]. That is, DynaVista can perform both stochastic and deterministic simulations with (or without) additional noise. The simulator is built for Monte Carlo-style simulations, takes random initial states as inputs and then tracks the trajectory of each node through time. Long-term phenotype expression probabilities can then be estimated, as well as network dynamics with (and without) controls.

For a simple toy example, consider the network in **Figure 1**. Under traditional synchronous (or asynchronous) update schedules, various features of the state space can be lost, while fixed points are always upheld. However, under SDDS these features are maintained and now have associated transition probabilities.

**Figure 1.**
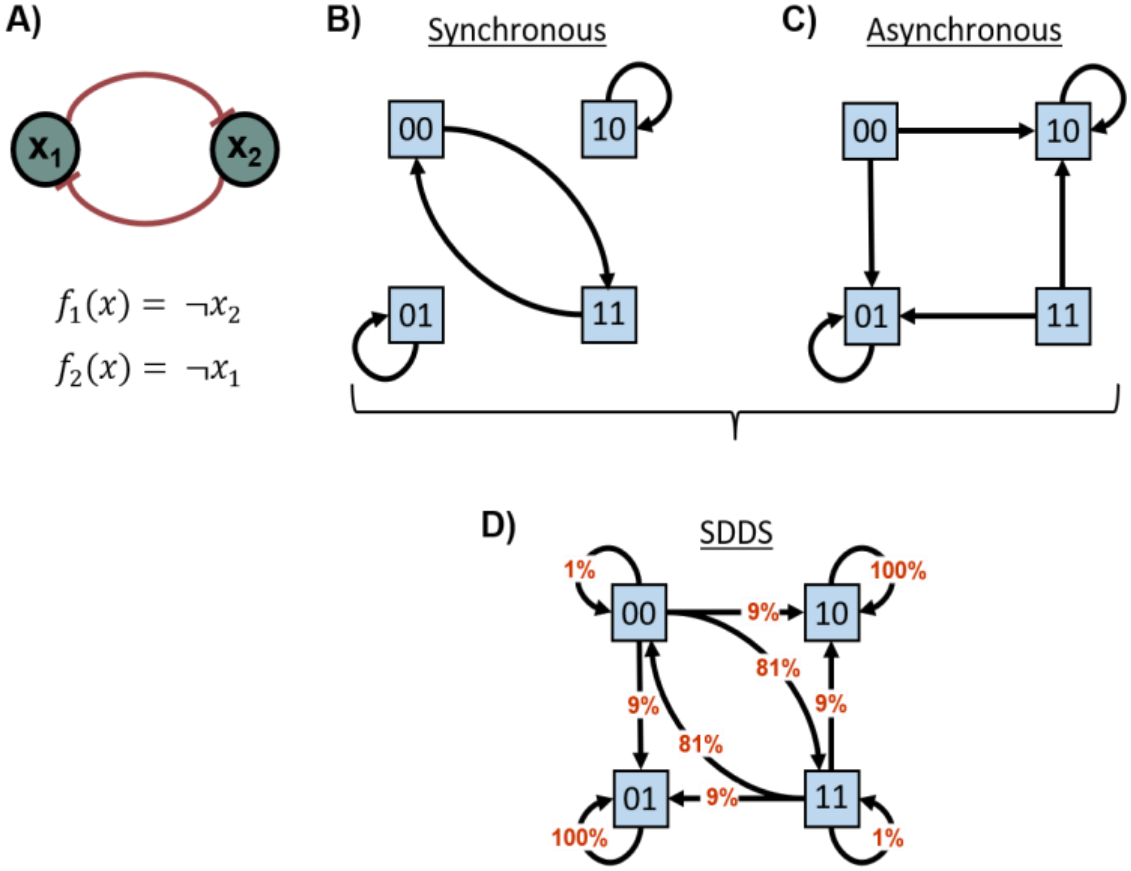
Toy example of SDDS. **A)** Wiring diagram with defining functions. **B)** State space under synchronous update schedules. **C)** State space under asynchronous updates. **D)** State space via SDDS assuming update propensities of 0.9.

### 2.2 Markov chains and long-term dynamics

The foundation of an SDDS model is a discrete time Markov chain (MC), which can be thought of as a random walk that has no long-term memory. Formally, an MC is a sequence of random variables *χ*_1_, *χ*_2_, *χ*_3_, … over a finite state space in which the distribution of the next state depends only on the current state,

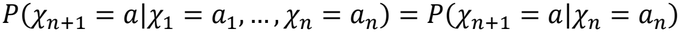

and the transition probabilities are independent of *n*. As before, the transition probability from state *j* to state *i* is *P*_*ij*_ = *P*(*j* → *i*), which are collected into a transition matrix *A* = [*P*_*ij*_] where each column sums to one. Given an initial state distribution of *x*_0_, after *n* steps we have *x*_*n*_ = *A*^*n*^*x*_0_. Thus, for a trajectory (random walk), we achieve a path *π* = *π*_1_ · *π*_2_ ⋯ *π*_*l*_ where *l* indicates the total steps, and the probability of the path is the product of its step-wise transition probabilities

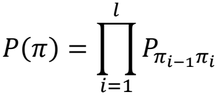

Notably, these properties hold with mixed-state models as well. A derivation of this result and a review of the underlying probability-theory definitions are given in [2]. Once our transition probabilities are established in transition matrix *A*, we can determine the steady-state distribution to evaluate the model’s long-term behavior. If *A* is regular (*A*^*k*^ for some *k* has all positive entries), then the *Perron-Frobenius* theorem guarantees a unique stationary distribution. However, the existence of fixed points produces absorbing states that can make *A* non-regular. To address this, noise is added via the “Google matrix” *G* = *gA* + (1 − *g*)*K*, where *g* ∈ [0,1] is constant and *K* is a 2^*n*^ × 2^*n*^ matrix with entries 1/2^*n*^. This adds noise to make *G* regular, recovering a unique (approximate) stationary distribution via *Perron-Frobenius* [3]. Note that the exponential growth of G limits this approach for large networks (> ∼16 nodes; the exact Google matrix is gated at n ≤ 12, i.e. 4096 states), which is where SDDS in DynaVista can provide approximations via simulations or a sampling approach.

### 2.3 Implementation and functionalities

DynaVista is a modular Python package built on standard scientific Python dependencies. It remains faithful to its MATLAB parent while improving efficiency and adding functionality. **Figure 2** summarizes the user workflow from installation and simulation to analysis, with each component implemented as an independently verifiable module.

**Figure 2.**
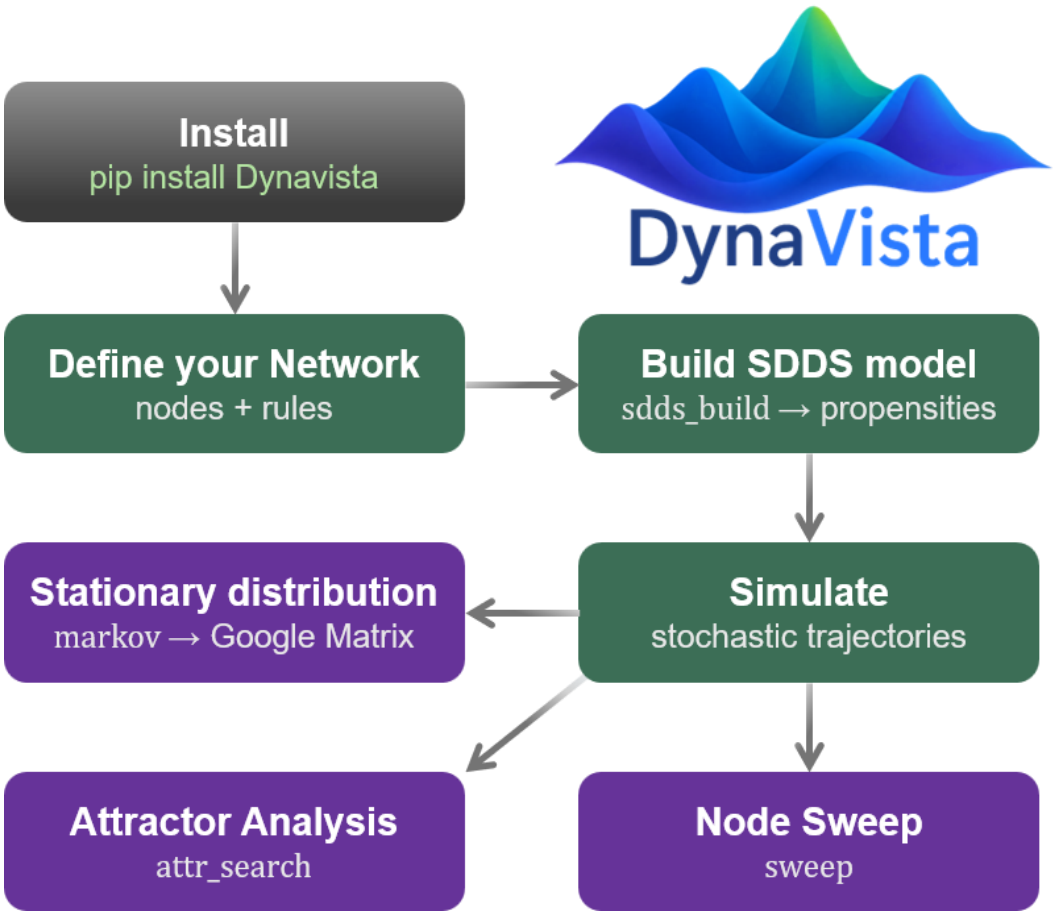
Logo and workflow diagram for DynaVista, from install to endpoint analysis

#### Building the SDDS model

The number of inputs to each Boolean function is given by a vector *nv* (number of variables), and the regulators of each gene are stored column-wise in an *mxn* matrix *varF* (variables of *F*), where *m* is the maximum in-degree and unused entries are set to ‘*−1’*. From these, the first improvement is that now *sdds_build* precomputes a truth-table lookup once and updates are a vectorized lookup table. MATLAB SDDS_Build calls symbolic substitutions on every cell of every node’s truth table.

DynaVista parses each rule once, evaluates it numerically across its input states, removing the symbolic steps from the per-cell loop.

Next, MATLAB computed each node’s truth-table row index one node at a time, rebuilding the positional-weight vector on every call (SDDSNextState). DynaVista precomputes these weights and input positions once in *build_lookup* and computes all row indices in a single array operation. The arithmetic per-node is identical, however, now it is applied to every node at once through NumPy rather than sequentially. Second, a stochastic gate decides whether the node actually transitions to the defined state or stays as is, using node-specific activation and degradation propensities. Both DynaVista and MATLAB use the same process, but they differ in how the targets are searched.

For an example, consider the six-node T-LGL leukemia network (TLGL6; nodes S1P, FLIP, FAS, Ceramide, DISC, Apoptosis) found under *‘\examples’* on the repository. Assume we start with the state in which S1P and FAS are ON and the other four are OFF: x = (S1P=1, FLIP=0, FAS=1, Ceramide=0, DISC=0, Apoptosis=0). For simplicity we will track Ceramide, whose inputs are S1P, FAS, and Apoptosis. In the current state those inputs are (1, 1, 0). MATLAB takes Ceramide’s turn in the loop, multiplies its inputs by the weights (4, 2, 1), which are simply base-2 place values, to get a row number (1 × 4 + 1 × 2 + 0 × 1 = 6) and reads the output (0) from row six of Ceramide’s truth-table column.

DynaVista computes the row number for Ceramide as one entry of its *row_indices* array, using the same inputs and the same precomputed “positional weights per slot” from *pows*, and reads the same output of zero. Extending this to all six nodes, MATLAB’s loop and DynaVista’s single operation return the identical row numbers [0, 0, 2, 6, 4, 0] and ultimately the identical target (output) vector (1, 1, 0, 0, 1, 0).

Therefore, given a network and a matrix of propensities, sdds_run advances a single trajectory: at each step every node evaluates its rule and moves toward the determined value with its activation/degradation propensity or holds. Then, sdds_sim runs an ensemble of independent trajectories (Monte Carlo simulations), returns the per-node time courses and their mean, from which endpoint phenotype distributions are read. A noise variant (sdds_sim_noise) adds an independent per-node flip probability on top of the propensity dynamics. Under DynaVista ensembles can be parallelized with joblib, and each trajectory draws its random state from a NumPy SeedSequence.

#### Input, perturbations, and plotting

Another major update is that the parsers module reads several common formats (BoolNet, BooleanNet, plain rule text, adjacency CSV, and truth-table CSV) through one parse_network entry point. This means that regardless of how the Boolean (or discrete) functions are formatted, DynaVista can still build the SDDS model. The previous MATLAB version required polynomial functions only. Node or edge knockouts/knockins (fix_node, fix_edge) and single- or pairwise sweeps (sweep) let a user reproduce mutant analyses and rank perturbations by how far they shift the phenotype distribution. The *plotting* module draws trajectory, endpoint, basin, and stationary-distribution figures, and run_from_config reproduces a whole per-network analysis from a single configuration file. Each of the five example networks used to validate DynaVista ships with such a .config file.

Specifically, the sweep module can act as a brute-force identification of key individual network components governing each phenotypic output using a single-node perturbation screen. Each node is fixed to a knockout (0) or overexpression (1) state while all other nodes evolve according to the modified network’s update rules. For each perturbation, the SDDS is simulated over an ensemble of independent runs to their endpoints, and the resulting frequency of each phenotype is recorded. Perturbation effects are quantified as the difference (delta) between the perturbed and wildtype (WT) phenotype frequencies, such that positive values indicate an increase and negative values a decrease relative to WT. Further, one can screen for single-node controls on mutant systems by changing the network (WT vs mutant) used as the reference. Since the screen is simulation-based, results reflect finite-time stochastic dynamics rather than exact attractor probabilities.

#### Markov analysis

The markov module analyzes the chain that is induced by the SDDS dynamics. For sufficiently small networks (n ≤ 12) it builds the transition matrix, forms the propensity-weighted Google-matrix, and solves the stationary distribution. On the TLGL6 example (6 nodes, 64 states - markov_validation_TLGL6.ipynb) the MATLAB reference is matched to numerical precision, shown in **Supplementary Table 1**.

Since the stationary distribution is only computable for small state spaces, approximations for larger networks can be identified two ways. First, using SDDS itself as a Monte Carlo ensemble gives an empirical estimate of the stationary distribution that improves with the number of runs and initializations. Alternatively, stationary_distribution_sampled runs multiple deterministic trajectories from random starting states, counts the states they visit, and adds a small uniform escape probability so the chain has a unique stationary distribution. Because it follows the deterministic dynamics rather than the stochastic SDDS chain, it is classified as a ranking heuristic, where top-ranked states most reliably recover the true attractors, but mid/low rank probabilities are not expected to match the exact distribution.

### 2.4 Performance evaluation

Computational performance of DynaVista against its MATLAB implementation was evaluated using three complementary benchmarks: 1) direct time comparison, 2) simulation scaling with network size, and 3) simulation throughput as a function of ensemble size. All timings were obtained using Python’s time.perf_counter(), and each reported result was based on five independent timed repetitions. The runtime performance was recorded and compared via basic descriptive statistics (median, mean, standard deviation, minimum, maximum) and raw results were retained for diagnostics and reproducibility. Every comparison is valid only on matched hardware, and the improvements referenced here are those measured on one machine; numbers from any other machine may deviate.

#### Comparison with MATLAB-SDDS

DynaVista is validated against the reference MATLAB implementation on five published networks that vary in order of magnitude: TLGL6 (6 nodes)[17], PDAC_small (22 nodes)[5], KLK (38 nodes), TLGL_large (60 nodes)[17], and PDAC_large (69 nodes)[4-6]. Four of the five networks used have been previously published and well-established, where KLK model is currently pending publication. The KLK_spotcheck.ipynb file confirms correct network construction, simulations (WT, mutant, and control), timing, and plotting compared to MATLAB as ground truth. Although DynaVista supports deterministic attractor enumeration for sufficiently small networks, its primary attractor-analysis workflow relies on externally supplied attractor sets. Attractor data are precomputed externally and imported; attr_search matches simulation endpoints to this supplied attractor set rather than computing attractors. For each of the above examples, we provide a pre-written .*config* file under the respective */examples* folder. The test suite has 45 tests covering rule parsing, lookup correctness, simulation shape and reproducibility, mutations, parallel-seed determinism, and attractor (endpoint reading) and Markov validation. Operations independently benchmarked include network construction (build), ensemble simulation (sim +/- noise), and Markov analysis (markov).

MATLAB reference timings were obtained from sdds_benchmark.m datasets generated from our prior toolkit (see https://github.com/drplaugher/PCC_Mutations/Code/MatlabToolboxes). Relative improvements in speed were calculated as fold-change. For stationary distribution analysis, exact state-space enumeration was used These compare DynaVista against the original published MATLAB-SDDS toolbox run as-is on matched hardware; the construction gains reflect DynaVista vectorizing steps the original toolbox performed per cell. We only have a direct comparison of TLGL6 since exact enumeration is gated at n ≤ 12 and every other example network exceeds this. For networks exceeding this gate, a sampled stationary-distribution estimator was used instead.

#### Scaling with network size

To characterize computational scaling independently of the structure of the five experimentally validated networks, synthetic random Boolean networks containing 5-2000 nodes were generated. Each node was assigned up to three randomly selected regulatory inputs and a randomly generated Boolean truth table. A fixed base random seed was used, with the network-specific seed offset by network size to generate reproducible but distinct networks. For each network size, simulations (+/- noise) were evaluated using 3,000 trajectories, 20 simulation steps, and a noise parameter of g=0.01. Each network was built once before timing, and five timed repetitions were performed for each simulation condition. The median runtime was plotted as a function of network size on log-log axes.

#### Throughput as a function of ensemble size

Simulation throughput was evaluated using the 38-node KLK model as an anchor network. Ensemble sizes of 100, 500, 1,000, 2,000, 3,000, 5,000, and 10,000 trajectories were evaluated using 20 simulation steps with a noise parameter of g=0.01. For each condition, run time and throughput were calculated as the number of trajectories simulated per second, then plotted as functions of ensemble size.

#### Reproducibility

All benchmark figure data are provided in two forms: summary tables containing the calculated timing statistics and raw tables containing the individual timing measurements from every repetition. The figure-generation (generate_figures.py), benchmark.py, and sdds_benchmark.m scripts are all available and can be run as is to reproduce results. These define network sizes, ensemble sizes, simulation steps, noise level, and number of repetitions used.

## 3 Results

All computations were performed on a standard 64-bit Windows 11 Pro desktop computer equipped with a 13th-generation Intel Core i5-13500H processor (2.60 GHz) and 32 GB of RAM.

### 3.1 Benchmarking

As shown in **Figure 3A**, SDDS_Build is where the largest improvements were observed. Across the five networks, DynaVista built the SDDS structures roughly 28-44 times faster than MATLAB on four networks (10x faster on TLGL_large). Simulations using 1000 random initializations and 300 steps show a size-dependent pattern. With the six-node TLGL6 (TLGL-small) network, DynaVista is modestly slower than MATLAB, but this reverses as networks grow, reaching roughly 3.4-fold in PDAC and 3.8-fold in TLGL large models. The Markov analysis is not directly comparable since every network except TLGL6 has greater than 20 nodes. However, DynaVista returned the stationary estimate in under 1.5 seconds on the largest model (PCC_large), see GitHub (DynaVista/examples/results_report.html).

**Figure 3:**
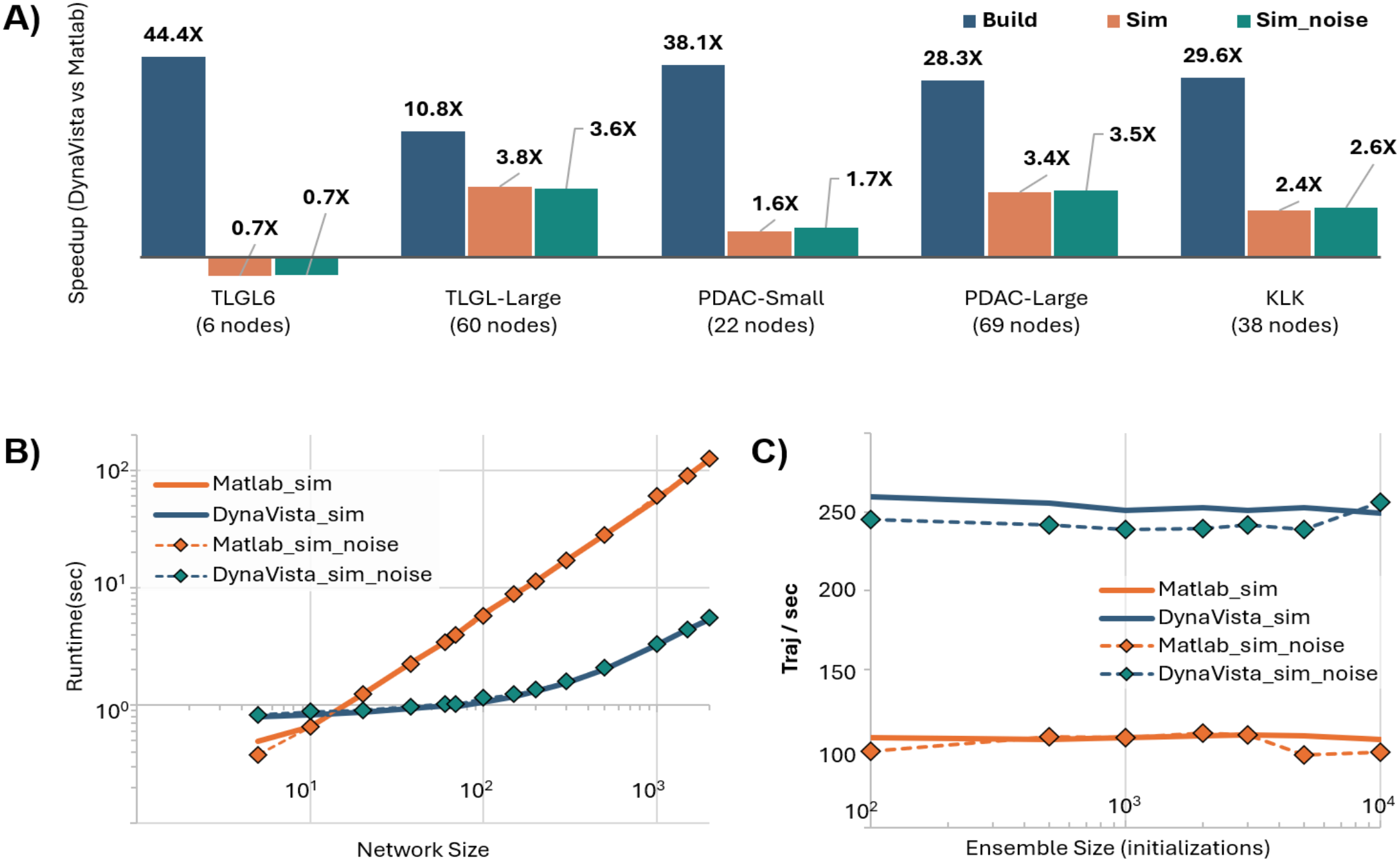
Benchmarking, scaling, and throughput. **A)** Five models are shown comparing building and simulating five models. Changes are fold-change **B)** Runtime scaling as network size increases, using randomly generated synthetic networks. **C)** Runtime and throughput scaling as ensemble size (number of random initializations) increases using KLK as an anchor model.

### 3.2 Scaling and throughput

Runtime was observed (empirically) to scale sub-linearly with network size, with larger increases efficiency as networks grew larger. In the synthetic networks, MATLAB was nominally faster for small networks, whereas DynaVista was faster at 20 nodes and above (**Figure 3B**). Without additional noise, DynaVista runtime increased from 0.81 seconds at 5 nodes to 5.36 seconds at 2,000 nodes, compared with 0.49 s and 122.30 seconds for MATLAB, respectively; a relative speedup increase of 22.8-fold at 2,000 nodes. With additional noise, the corresponding speedup was 22.5-fold (**Supplementary Figure 1A**).

Next, holding the network size constant using the KLK model as an anchor, DynaVista achieved an average of 253 trajectories per second (243 trajectories/sec with noise), compared to 107 trajectories per second (103 with noise) for MATLAB (averaged across ensemble sizes; **Figure 3C**). Runtime increased approximately linearly with the number of initializations, and speedup remained within 2.2–2.6-fold across 100–10,000 trajectories (**Supplementary Figure 1B**). Together, these results indicate that the relative advantage of DynaVista in these benchmarks was more dependent on network size than ensemble size.

### 3.3 Application

To highlight the basic utility of DynaVista, we provide the results of the full pipeline for the small TLGL model in **Figure 4**. We established the configuration file and ran the simulations with and without controls, then assessed the distribution of endpoints among the supplied attractors. A single-node sweep was performed, and we see that S1P (OFF), Ceramide (ON), or DISC (ON) are potential candidates to increase the apoptotic phenotype in this model. Lastly, we compared the stationary distributions using the exact and sampled approaches. The two highest-ranked states remain unchanged; however, the intermediate- and lower-ranked states have different orderings. This illustrates the utility of the sampled analysis for prioritizing dominant states, rather than for recovering exact SDDS probabilities. The complete pipeline for the small TLGL model finished in about 7 seconds. We also provide results from the other example models for readers to check against, and the largest model (PCC_large) completed in less than two minutes. Users are encouraged to read the documentation for all possible utilities and customizations, and see sample outputs for all models under examples/results_report.html.

**Figure 4:**
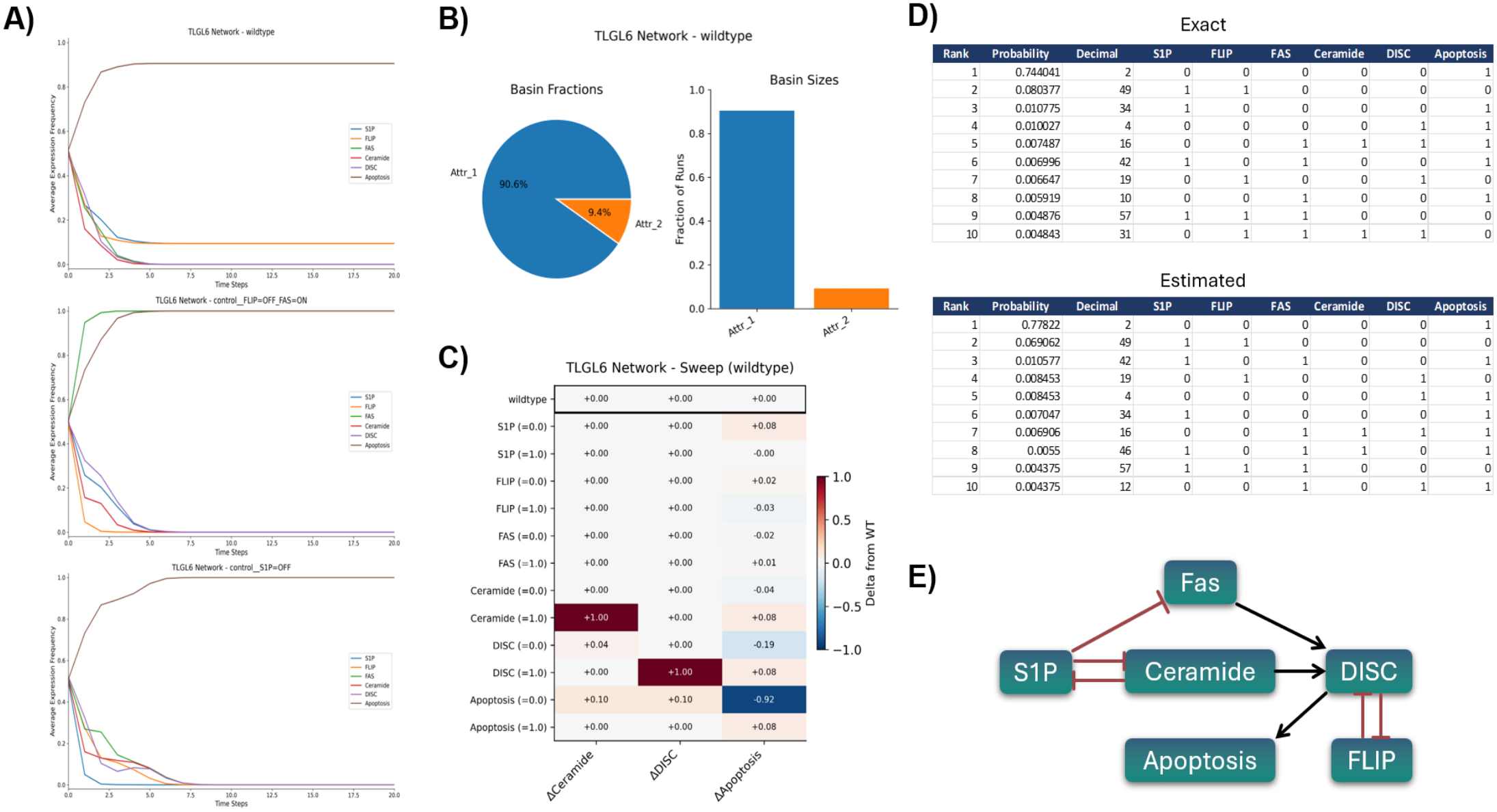
TLGL6 Application. **A)** Simulations under WT, single and double controls. **B)** Attractor basin sizes for WT shown two ways, based on externally generated attractor information **C)** Single node sweep (left - ON/OFF) showing impact on selected phenotypes (bottom). Red indicates an increase in respective phenotype; blue indicates a decrease. For this example, 100% apoptosis is desirable and increases in its column are positive outcomes. **D)** Stationary distributions using both the exact and estimation methods. **E)** Wiring diagram of TLGL6 without apoptosis edges shown, for better aesthetics

## 4 Discussion

DynaVista provides a Python implementation of the stochastic discrete dynamical systems (SDDS) framework [2, 3] for Boolean network modeling, bringing propensity-based stochastic simulation and long-term dynamical analysis into a modular, open-source workflow. This new implementation reproduces the core behavior of the MATLAB reference across five biological networks while providing more flexible input formats, more efficient construction models, perturbation (i.e. mutation and control) utilities, ensemble simulation, visualization, and reproducible configuration-based analyses. Together, these features provide a practical interface for researchers who want to incorporate stochastic discrete dynamics into Python-based systems biology workflows.

The largest performance gains were observed during network construction, followed by improvements in simulation performance as network size increased. Notably, MATLAB remained nominally faster for the smallest networks, and the synthetic scaling analysis showed a crossover between 10 and 20 nodes. Further, the relative performance was consistent across the ensemble sizes tested for KLK. These scaling results are empirical measurements rather than formal computational-complexity bounds, and performance will depend on hardware, network structure (including regulatory in-degree), simulation length, and ensemble size. Importantly, the benchmarking is with the original MATLAB implementation, as this is the best gauge for overall improvement.

The Markov-analysis component extends the simulator beyond trajectory-level sampling by providing a stationary distribution analysis for sufficiently small state spaces. For the six-node TLGL6 model, the resulting state ranking and probabilities reproduced those known from the MATLAB reference. For larger networks, direct state-space enumeration becomes impractical because the number of states grows exponentially with network size (2^n^). DynaVista provides sampled analyses that should be interpreted differently from the exact calculation. The sampled estimator is an attractor-approximating heuristic and is not expected to reproduce the exact stationary probabilities of the underlying SDDS process.

DynaVista is intentionally complementary to existing Boolean-network software rather than a replacement for deterministic attractor-analysis and control packages. Established Python tools provide capabilities for deterministic dynamics, attractor identification, control, and Boolean-network generation, whereas DynaVista focuses on propensity-based stochastic simulation and the associated Markov framework. Though, it can also perform deterministic simulations by setting propensities equal to one. Importantly, its parser and configuration interfaces provide routes for interoperability with models developed using other software.

While many improvements have been made with DynaVista, there are still limitations relative to the scope of the package. Exact Markov analysis remains restricted by state-space growth, and the sampled large-network analysis provides ranking information rather than an exact stationary distribution. DynaVista provides deterministic attractor enumeration only for small networks, and scalable attractor discovery is out of scope. It is well-established that computing attractors is an NP-hard problem, and it is recommended that users run complementary software, e.g. pystablemotifs [9, 11] and import the resulting attractor information. Lastly, SDDS simulation requires a pre-defined network with specified update functions. Discrete functions can widely shift the landscape under variable rules, and this remains a vulnerability in the field as a whole. For example, if interactions between two nodes are incorrectly represented as OR rather than AND in a multi-input update rule, predictions may change considerably. Future development will focus on incorporating equation learning and control theory techniques with validation of targets under various mutation scenarios, within a web-browser interface.

In conclusion, DynaVista is an open-source and expandable implementation of SDDS that combines stochastic simulation, perturbation analysis, and long-term dynamical analysis within a Python workflow. By improving computational efficiency and interoperability with common Boolean-network formats, DynaVista lowers the practical barrier to applying SDDS methods in contemporary workflows. Current and future improvements are expected to make discrete network simulation accessible beyond systems biology.

## Funding

This work was supported by the National Cancer Institute [K99CA303792]. NCI had no role in design, analysis, or preparation of the article.

## Author Contributions

DRP conceptualized and conducted all aspects of the study, including methodology, software development, validation, formal analysis, investigation, data curation, visualization, and manuscript preparation and revision.

## Acknowledgements

DRP would like to thank David Murrugarra for his helpful advice and insightful discussions. DRP would also like to recognize the early foundational work by David Murrugarra, Boris Aguilar, Alan Veliz Cuba, Ilya Shmulevich, Harri Lahdesmaki, and Reinhard Laubenbacher. All original code was provided by and independently verified by DRP, including analysis and manuscript preparation, with Claude Opus 4.8 used as a coding assistant and for minor language polishing.

## Conflict of Interest

None declared.

## State spaces

In the first case, a trajectory is a sequence 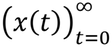 given by the difference equations *x*(*t* + 1) = *F*(*x*(*t*)) for all *t* ≥ 0. The A node *s* ∈ *S* is called transient if *f*^*k*^(*s*) ≠ *s* for all *k* > 1, a node *s* ∈ *S* is called periodic (or cyclic) if *f*^*k*^(*s*) = *s* for some *k* ≥ 1, and a node *s* ∈ *S* is called a fixed point if *f*(*s*) = *s*. We can also think of the phase space as having strongly connected components (SCCs), where a SCC is said to be terminal if it has no outgoing edges. Thus, a transient state is not in a terminal SCC, a cyclic attractor is in a terminal *k*-cycle (*k* = 1 is a fixed point), and any instance of an SCC otherwise is a complex attractor.

## Markov analysis

**Supp Table 1:** Stationary distribution validation confirming MATLAB vs DynaVista results for the TLGL6 model. States are shown in both decimal and multi-state (Boolean vectors).

| **rank** | **matlab_state** | **dynavista_state** | **multi-state** | **matlab_prob** | **dynavista_prob** |
|---|---|---|---|---|---|
| **1** | 2 | 2 | 000001 | 0.744041 | 0.744041 |
| **2** | 49 | 49 | 110000 | 0.080377 | 0.080377 |
| **3** | 34 | 34 | 100001 | 0.010775 | 0.010775 |
| **4** | 4 | 4 | 000011 | 0.010027 | 0.010027 |
| **5** | 16 | 16 | 001111 | 0.007487 | 0.007487 |
| **6** | 42 | 42 | 101001 | 0.006996 | 0.006996 |
| **7** | 19 | 19 | 010010 | 0.006647 | 0.006647 |
| **8** | 10 | 10 | 001001 | 0.005919 | 0.005919 |
| **9** | 57 | 57 | 111000 | 0.004876 | 0.004876 |
| **10** | 31 | 31 | 011110 | 0.004843 | 0.004843 |

## TLGL6 sweep results

To illustrate the perturbation-sweep interface, we screened every node of TLGL6 at knockout (fixed to 0) and overexpression (fixed to 1), ran an SDDS simulation for each of the resulting conditions, and compared phenotype endpoint frequencies against wildtype. In the wildtype network, Apoptosis reaches roughly 0.90 endpoint frequency, consistent with the model’s known apoptotic outcome. The sweep recovers the expected control structure of the pathway: knocking out Apoptosis itself removes essentially all apoptotic endpoint (a change of about −0.92), and knocking out DISC, its immediate upstream activator, produces the next-largest reduction (about −0.19). Knockouts of FAS and Ceramide give smaller reductions, and knocking out the pro-survival node S1P instead raises apoptosis slightly (about +0.08). The ordering of these effects tracks the topology of the pathway, with the effect size falling off with distance from the apoptotic output, which is what a working control screen should show.

The sweep reports simulation endpoint frequencies under stochastic dynamics, not basin sizes or attractor probabilities. The complementary attractor view comes from the stationary-distribution estimate on the same network, which ranks the apoptotic fixed point as dominant (stationary weight about 0.71) and the survival state (S1P and FLIP ON) second (about 0.06), with the remaining weight spread across cycle members. The two readouts agree on the biology: apoptosis is the dominant long-run outcome, and its strongest single-node dependency is DISC.

**Supp Figure 1:**
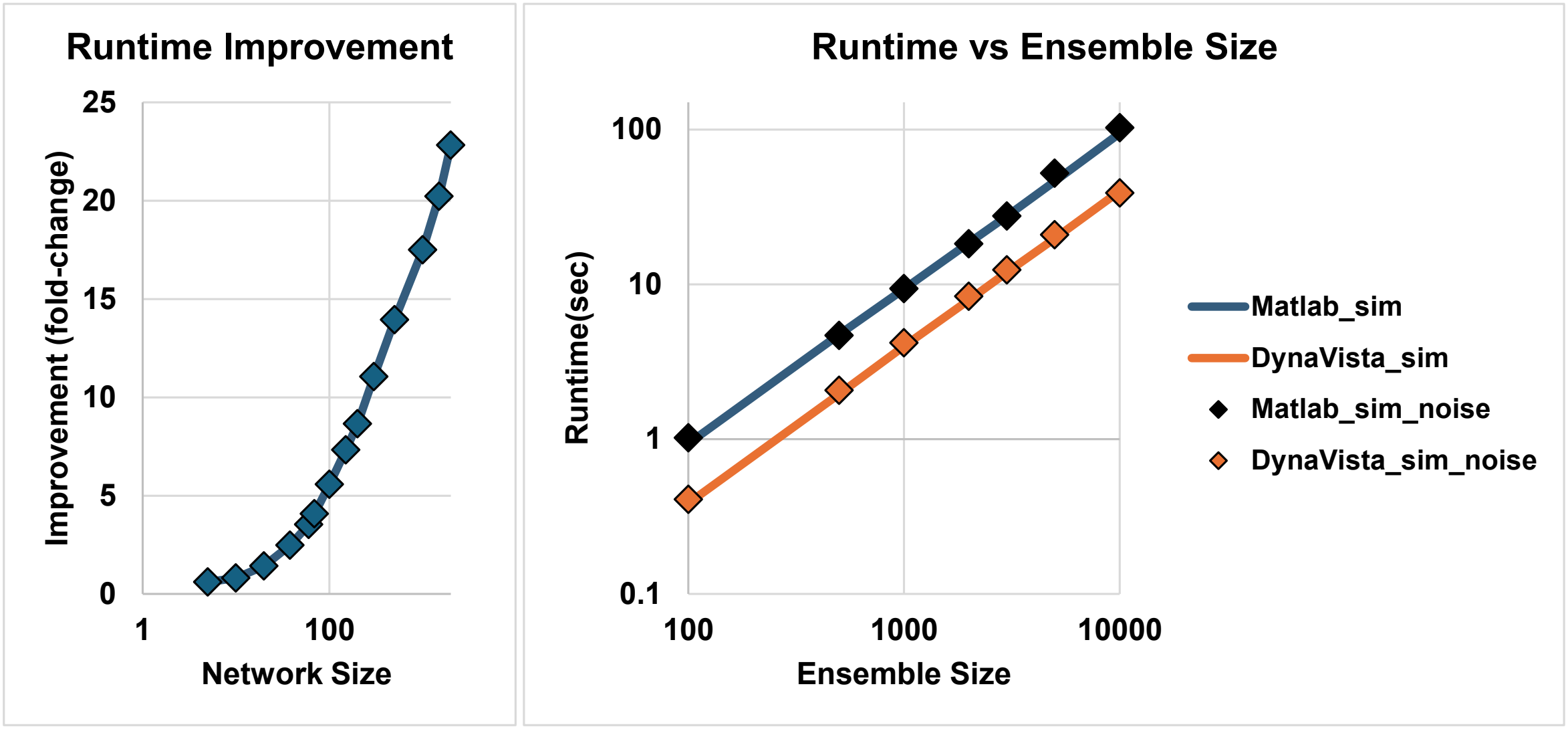
A) Improvements to runtime, shown to scale with network size using synthetic networks. B) Runtime improvement approximately doubles, regardless of ensemble size

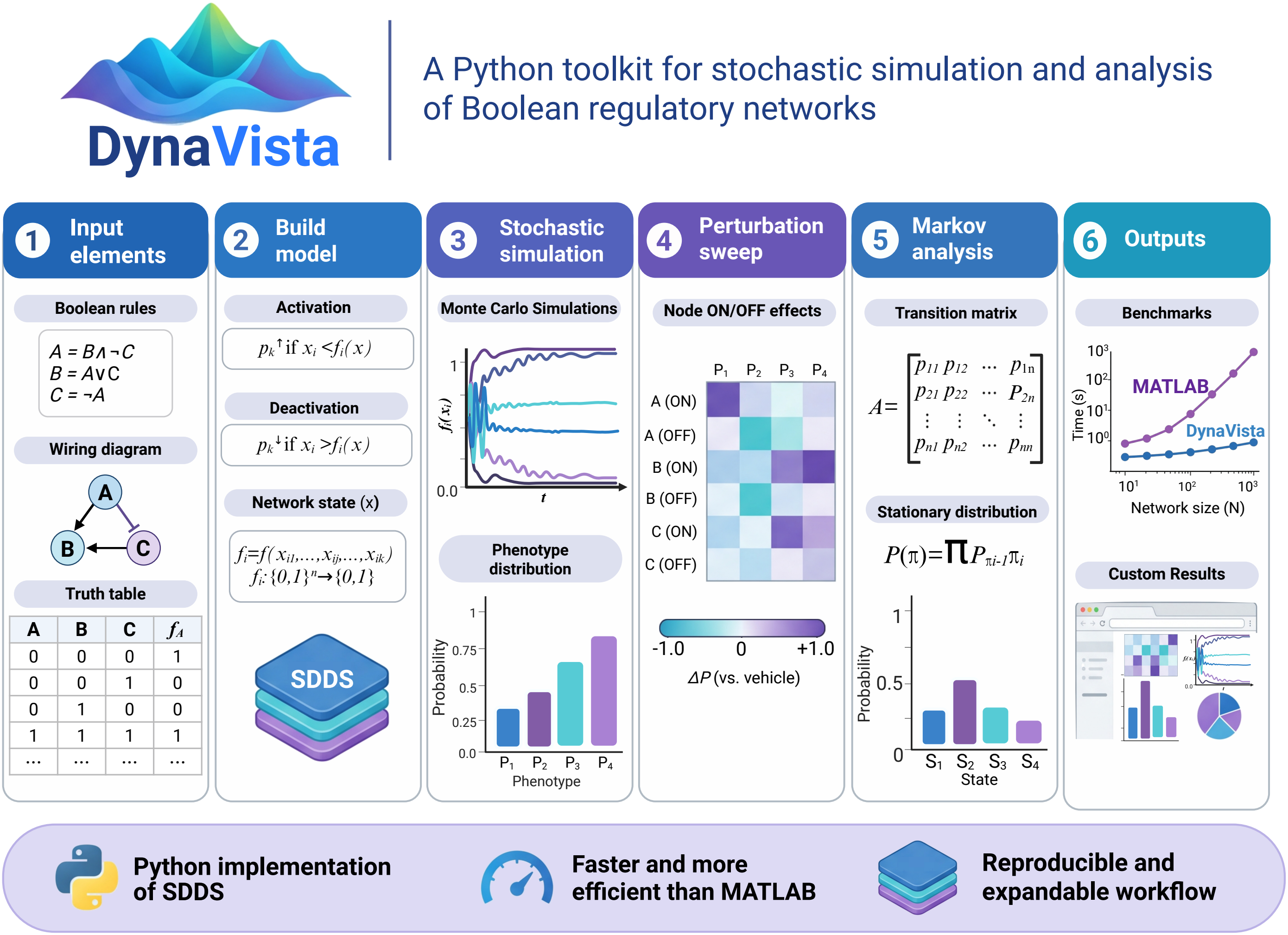

## Notes

https://github.com/drplaugher/DynaVista

### Competing Interest Statement

The authors have declared no competing interest.

